# Cytosolic ATF4 Condensates Confers Chronic Stress Resilience in the Brain

**DOI:** 10.64898/2026.12.08.772283

**Authors:** Hashim Ashraf, Amanda Casey, Nathan M. Stewart, Naqi Zaidi, Katherine Wert, Kim Orth, Helmut Krämer, Shashank Shekhar

## Abstract

Protein misfolding and resulting proteostasis collapse are hallmark feature of neurodevelopmental, metabolic and neurodegenerative diseases. While transient activation of the Unfolded Protein Response in the Endoplasmic Reticulum (UPR^ER^) aids in restoring homeostasis through nuclear translocation of the transcription factor ATF4, sustained UPR^ER^ activation canonically triggers apoptotic cell death. Nevertheless, under persistent ER stress cells survive for decades despite elevated ATF4 levels, a paradox unresolved by canonical signalling models. Here, using different chronic UPR^ER^ models in *Drosophila* and mice, including a preclinical mouse model of severe neurodevelopmental delay and neonatal diabetes, we uncover a spatial mechanism of chronic stress adaptation. Unlike canonical UPR^ER^, chronic stress in the brain drives cytosolic sequestration of elevated ATF4 into ribonucleoprotein (RNP) granules together with XRP1, Caprin, dFMR1/FMRP, and mRNA. This physical partitioning excludes ATF4 from the nucleus, dampening downstream pro-apoptotic gene expression despite high ATF4 protein levels. Our findings reveal that cytosolic transcription factor condensates function as innate buffers, conferring long-term cellular tolerance to proteostasis collapse in the brain.

**Significance statement:** Protein misfolding and proteostasis collapse are fundamental drivers of diverse metabolic and neurodegenerative disorders, including Alzheimer’s, Parkinson’s, ALS, and Huntington’s disease. In these chronic conditions, the unfolded protein response in the endoplasmic reticulum (UPR^ER^) is persistently activated, yet affected neurons frequently survive for years or decades. The canonical UPR^ER^ model, which culminates in CHOP-mediated apoptosis under persistent stress, does not satisfactorily explain this prolonged neuronal survival. Here, we resolve this paradox by demonstrating that cells adapt to persistent UPR^ER^ through cytosolic sequestration of the transcription factors ATF4 and XRP1 within ribonucleoprotein (RNP) condensates. This spatial-partitioning excludes transcription factors from the nucleus, dampening pro-apoptotic signaling and establishing transcription factor condensation as an innate protective buffer that confers long-term brain stress resilience.

## Introduction

Proteostasis is maintained by a network of interdependent quality control mechanisms acting mostly in the endoplasmic reticulum (ER), the primary site of folding for secretory and membrane proteins. When cells experience ER stress, triggered by misfolded protein accumulation, they activate the unfolded protein response (UPR), a conserved signalling network with three branches controlled by IRE1α, ATF6, and the PERK kinase ^1,2^. PERK is prominently activated during protein stress to phosphorylate the translation initiation factor eIF2α at serine 51^3^. Phosphorylation of eIF2α is the convergence point of the Integrated Stress Response (ISR). The ISR can be induced by different stress sensing kinases, PERK, GCN2, HRI and PKR, each of them triggered by a distinct type of stress. S51-phosphorylated eIF2α acts as regulatory node stalling global translation while promoting translation of a specific subset of proteins including the transcription factors ATF4 and XRP1, which in turn promote transcription of genes that aid in resolving stress and restoring proteostasis^4,5^.

One of the consequences of ISR-induced global translation stalling is the formation of stress granules (SGs), a type of ribonucleoprotein (RNP) granule. SGs sequester the stalled RNAs and proteins made available by the ISR-triggered dissociation of polysomes^6^. This sequestration allows for conservation of RNAs, translation machinery, and energy while the stress lasts. Once the stress is resolved, SGs dissociate and the RNA pool re-enters translation, allowing for quick recovery of cellular homeostasis^7^. By contrast, when stress is too severe or prolonged and efforts to restore homeostasis fail, ISR instead can direct cells toward apoptosis^1,2^. Furthermore, under chronic stress conditions, SGs can persist, and their sustained presence is linked to the aggregation of disease-associated proteins and the progression of neurodegeneration^6^. Both mechanisms of ISR and SG formation are therefore double-edged swords: protective in the short term, but potentially harmful when chronically sustained.

In the ER, UPR is tightly regulated by the BiP chaperone, which acts as the master sensor of ER stress and is essential for the proper folding of nascent secretory and membrane proteins^8^. BiP activity is controlled by the Fic domain-containing protein (Fic) through reversible AMPylation. Fic-mediated AMPylation of BiP renders it inactive, while de-AMPylation restores its chaperone function^9,10^. This dynamic toggling allows cells to fine-tune the BiP activity in proportion to the folding burden in the ER. Loss of function in either Fic or BiP therefore disrupts ER protein quality control, leading to UPR^ER^ and downstream activation of the ISR^11,12^. Unlike the cell-autonomous ISR regulation by BiP and Fic, *Drosophila allnighter* (*aln*) function is cell non-autonomously required to prevent ISR activation^13^. The *aln* gene encodes a pseudokinase, whose function in ISR regulation is conserved in its human FAM69c/DIPK1C orthologue^13^. Loss of DIPK1C expression has been linked to neurodegenerative dementia^14^.

We previously showed that loss of sensory input in *Drosophila* induces the ISR throughout the brain and triggers non-canonical sequestration of the ATF4 and XRP1 transcription factors to RNP granules. This dampens the expression of their target genes, including targets that otherwise drive death of cells with chronic ISR activation. We named this non-canonical response a chronic stress protective response (CSPR), and found that it is evolutionary conserved as non-canonical ATF4-positive granules were also formed in thalamus and hippocampus of blind mice^15^.

We were interested in understanding whether CSPR is a phenomenon specific to sensory circuit dysfunction, or whether it represents a broader cellular response to chronic proteostatic stress of various origins. To test this, we genetically disrupted ER proteostasis through mutations in *fic*, *BiP*, or *aln* in *Drosophila*. We show that ER stress induced through these three mutations is sufficient to trigger brain-wide CSPR granule formation in a manner dependent on eIF2α phosphorylation. The resulting granules share the molecular and biophysical hallmarks of sensory quiescence-induced CSPR granules, including sequestration of ATF4, XRP1, p62 (Ref(2)p), and mRNA. We also found this process to be conserved in the hippocampus of mice mutant for FICD and FAM69C/DIPK1C, the ortholog to *aln.* Furthermore, similar granules were present in knock-in mice for FICD^R371S^, a mutation associated with neonatal diabetes and neurodevelopmental delays in human patients^16^ Together our data suggest CSPR granule formation is a broad ISR regulatory mechanism that operates during chronic stress representing another regulatory node in cellular responses to ER stress.

## RESULTS

### UPR^ER^ triggers brain-wide CSPR-linked granule formation

To test whether the role of CSPR as an ISR regulatory mechanism extends to other cellular conditions that also trigger ISR, we investigated mutations affecting the UPR^ER^ in *Drosophila* (**Fig. 1a**). Specifically, we examined the occurrence of CSPR-linked granules in adult brains in the *aln*^2^ and *fic*^30C^ null alleles^11,13^, and the *BiP*^T366A^ point mutant^12^. We immunostained adult head cryosections for ATF4 and XRP1-positive punctae, two hallmarks of CSPR granules^15^, and found them increased throughout the brain, in all three mutant backgrounds (**Fig. 1c-e**) compared to wild-type controls (*w*^1118^) (**Fig. 1b**). The increase in punctae was robust and reproducible across independent replicates, with *aln*^2^, *fic*^30C^, and *BiP*^T366A^ mutants, each displaying significantly elevated ATF4 and XRP1 punctae relative to controls (**Fig. 1f-g**). *aln^2^* and *fic^30C^* mutants also exhibited a similar increase in p62 punctae (**Fig. 1h**), a further marker of proteostasis dysfunction. The apparent increase of p62 punctae in *BiP*^T366A^ brains compared to controls was not statistically significant by one-way ANOVA (**Fig. 1c”,d”,e”,h**). However, a separate analysis of significance between wild-type and *BiP*^T366A^ using two-tailed Mann-Whitney showed a significant difference with a p-value of 0.0079. These data demonstrate that persistent disruption of ER proteostasis through different genetic lesions is sufficient to induce CSPR-linked granule formation throughout the *Drosophila* brain.

**Fig. 1:**
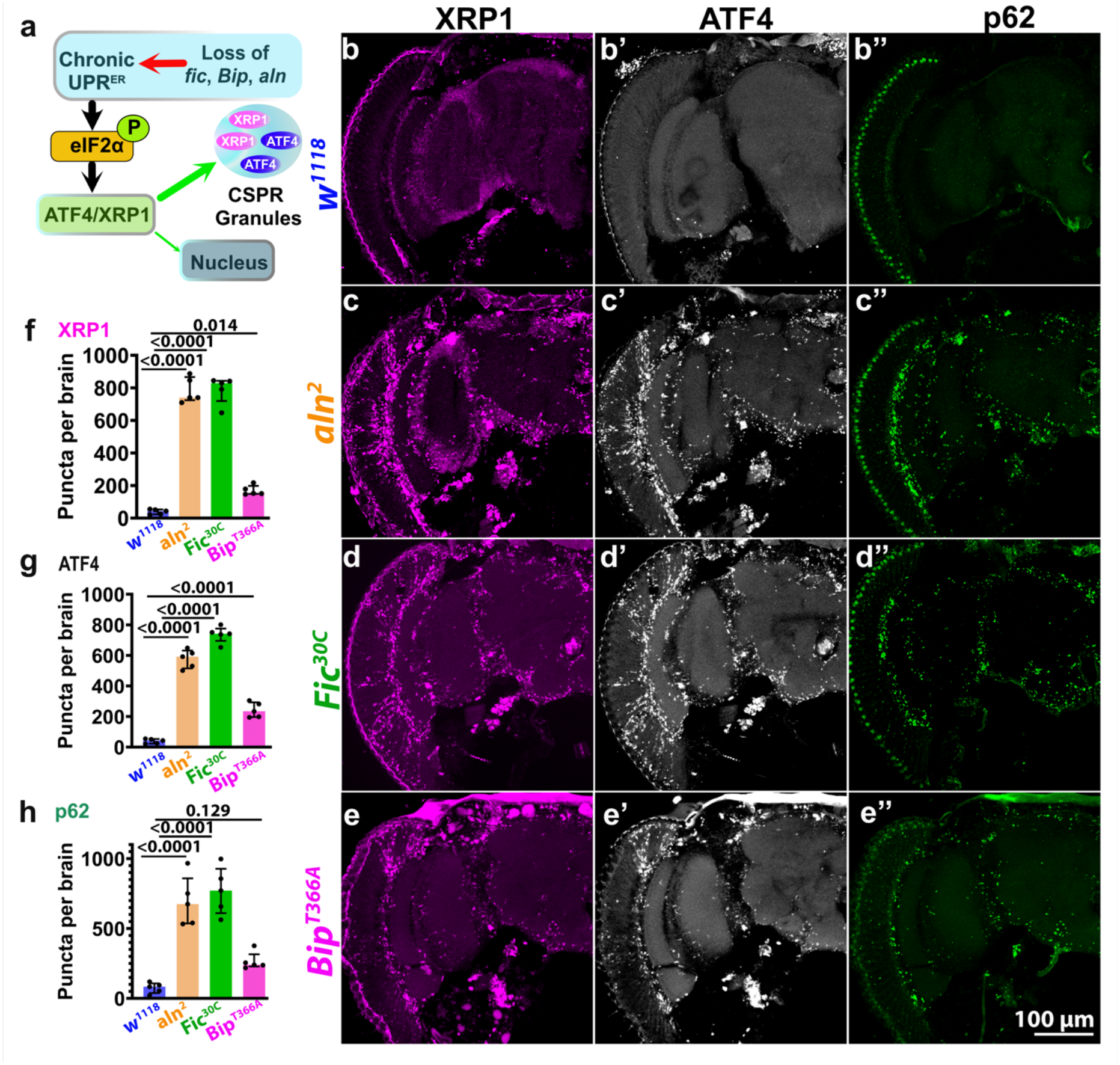
ER proteostasis disruption triggers ATF4, XRP1, and p62 punctae formation. **(a)** Schematic depicting ER proteostasis disruption by the *aln^2^, fic^30C^* and *Bip^T366A^* mutations. (b-e’’) Representative confocal images of adult *Drosophila* head cryosections immunostained for XRP1 (Magenta), ATF4 (grey), and p62 (green) in wild-type *w^1118^* (b, b’, b’’), *aln^2^* (c, c, c’’), *fic^30C^* (d, d’, d’’), and *Bip^T366A^* (e, e’, e’’) mutants. Scale bar for b-e’’ is 100 µm, shown in (e”). (f–h) Quantification of brain-wide punctae per fly brain for XRP1 (f), ATF4 (g), and p62 (h) across genotypes. Bar graphs show median with interquartile range; data pooled from three independent experiments n=5. Statistical significance was determined by one-way ANOVA followed by Tukey’s test for multiple comparisons. p values are indicated in each graph.

### UPR^ER^ stress-induced ATF4 and XRP1 puncta require eIF2α phosphorylation

To test whether this brain-wide granule formation triggered by ER proteostasis disruption depends on canonical ISR activation (**Fig. 2a**), we combined the *aln*^2^ mutant with the *eIF2α*^S50A^ allele. This allele abolishes eIF2α phosphorylation at the serine residue required for selective ISR effector translation^4,15^. Consistent with eIF2α phosphorylation driving the selective translation of ATF4 and XRP1, blind flies carrying the *eIF2α*^S50A^ allele do not form CSPR granules^15^.

**Fig. 2:**
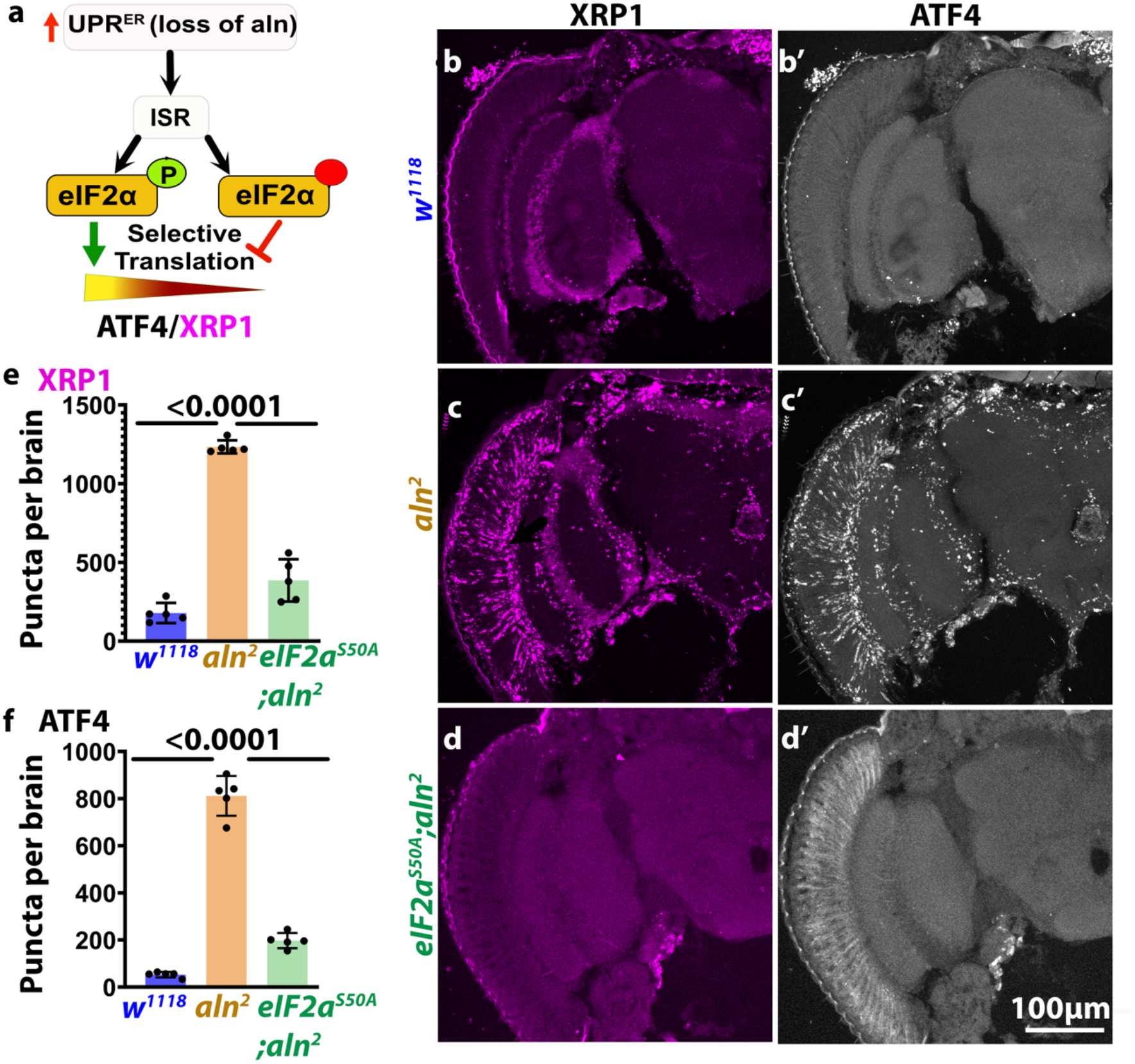
**CSPR granule formation in *aln²* mutants requires eIF2α phosphorylation. (**a) Schematic representing the experimental approach. (b-d’) Representative confocal images of adult *Drosophila* head cryosections immunostained for XRP1 (magenta) and ATF4 (gray) in *w^1118^*, (b, b’) *aln^2^* (c. c’), and *aln^2^; eIF2α^S50A^* double mutants (d, d’). Scale bar in (d’), 100 µm for b-d. Quantification of XRP1 (e) and ATF4 (f) puncta per brain for the indicated genotypes. Bar graphs show median with interquartile range; data pooled from three independent experiments and n=5. Statistical significance was determined by one-way ANOVA followed by Tukey’s test for multiple comparisons; p values indicated in graphs. Retinal signal in (d’) is due to presence of 3xP3-DsRed cassette.

Similarly, *eIF2α*^S50A^*; aln*^2^ double mutants displayed a marked and statistically significant reduction in brain-wide punctae of both ATF4 and XRP1 compared to *aln*^2^ mutants, with levels reduced to near wild-type (*w*^1118^) values **(Fig. 2b–d, quantified in e, f)**. These results establish that ER stress-induced CSPR granule formation in *aln*^2^ mutants is mediated through eIF2α phosphorylation-dependent ISR, mirroring the mechanism we previously described in models of sensory quiescence^15^.

To extend this finding to another ER proteostasis mutant, we performed the equivalent experiment in *fic*^30C^ mutants combined with the *eIF2α*^S50A^ allele. Consistent with the results in *aln*^2^, brain-wide XRP1 punctae were significantly reduced in *eIF2α*^S50A^*; fic*^30C^ double mutants relative to *fic*^30C^ mutants **(Extended Fig. 1a-d)** suggesting that eIF2α phosphorylation is required for CSPR granule induction regardless of the specific upstream ER stress trigger.

### Human *aln* ortholog Dipk1c can restore CSPR-granules in *aln* mutants

To test whether the brain-wide granule phenotype of *aln*^2^ mutants is specifically attributable to loss of *aln* function, we performed rescue experiments using a genomic *aln* transgene (gAln) (**Fig. 3a**). Expression of gAln in the *aln*^2^ background significantly reduced brain-wide punctae of ATF4 and XRP1 (**Fig. 3b-d, quantified in e & f**), suggesting that the phenotype is specific to loss of *aln*.

**Fig. 3:**
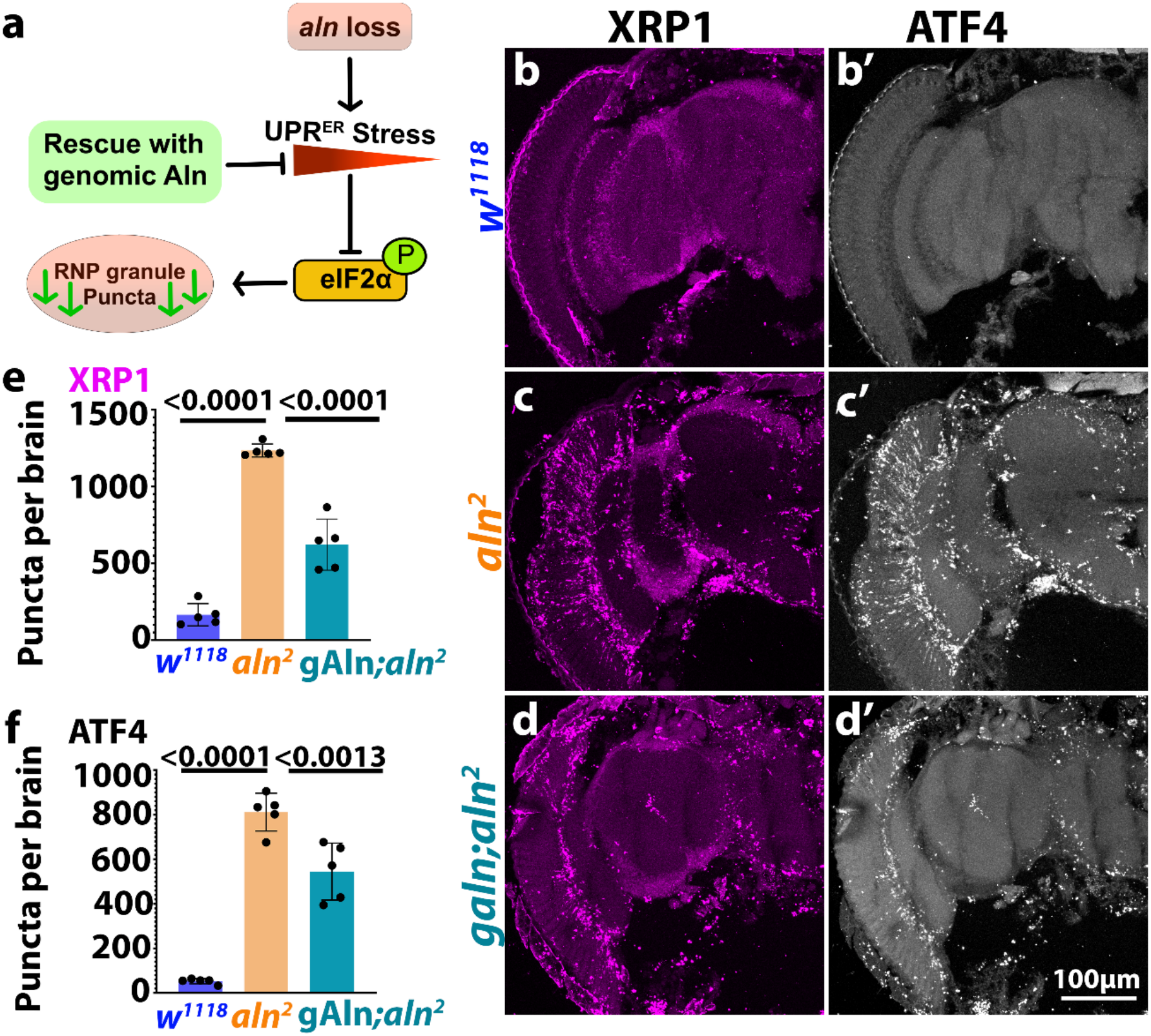
Functional rescue of proteostasis phenotype with genomic *aln*. (a) Schematic model depicting the experimental strategy: loss of *aln* function in *aln^2^* mutants is rescued by expression of a genomic a*ln* transgene (gAln). (b) Representative confocal images of adult *Drosophila* head cryosections immunostained for XRP1 and ATF4 in *w^1118^* (b, b’) *aln^2^* (c, c’) and gAln; *aln^2^* (d, d’). Scale bar, 100 µm in (d’) and is the same for (b-d). Quantification of XRP1 (e) and ATF4 (f) puncta per brain for the indicated genotypes. Data were pooled from three independent experiments and n=5. Statistical significance was determined by one-way ANOVA followed by Tukey’s test for multiple comparisons; p values indicated in graphs.

To test whether this Aln function is evolutionary conserved, we performed rescue experiments using human Dipk1c^WT^ under control of the endogenous *aln* promoter. We observed reduced numbers of ATF4 brain-wide punctae compared to *aln*^2^ mutants (**Extended Fig. 2a-b, & quantified in 2d).** Aln is a secreted pseudokinase that lacks key catalytic residues required for kinase activity observed in the human ortholog^13^. Interestingly, expression of the human Dipk1c^D297A^ mutant that lacks kinase activity^13^ in *aln*^2^ mutant flies similarly reduced the number of ATF4 brain-wide punctae compared to *aln*^2^ mutants (**Extended fig. 2c, c’, & quantified in 2d**), indicating functional conservation between the fly and human proteins. These data are consistent with an evolutionary conserved function of Aln/Dipk1C in maintaining ER proteostasis independent of its kinase activity.

### ER stress-induced condensates are RNP granules that share molecular features with CSPR-linked granules

To characterize the molecular identity of the ER stress-induced condensates, we further analysed their composition and spatial organization in *aln*^2^ brains relative to wild-type (*w*^1118^) controls.

High-magnification confocal imaging revealed that ATF4, XRP1, and p62 accumulated in discrete, clearly resolved cytosolic punctae in *aln*^2^ brains **(Fig. 4a-a’’’).** These granules were located outside of nuclei (see merged inset in **Fig 4a’’’**), establishing their cytosolic identity and distinguishing them from canonical nuclear ATF4 and XRP1 localization during transcriptionally active ISR.

**Fig. 4:**
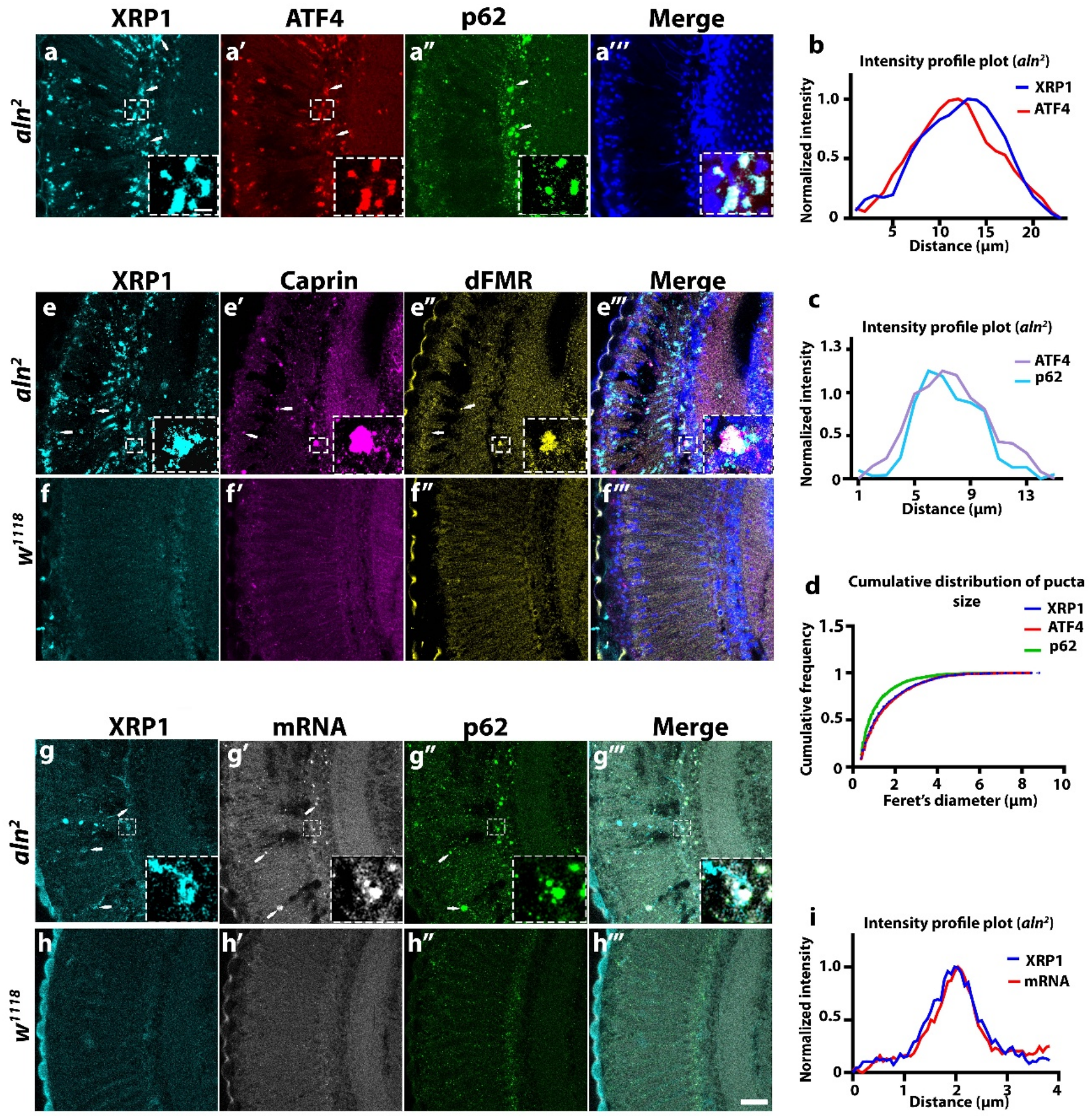
ER stress-induced RNP granules share molecular features with CSPR-linked granules. (a) High-magnification confocal images of *aln²* adult brain cryosections immunostained for XRP1 (cyan, a), ATF4 (red, a′), and p62 (green, a″), with merge (a‴). Insets show magnified granules; merged inset confirms cytosolic localization of punctae relative to nuclei. Arrows indicate examples of colocalization beyond the zoomed inset. (b) Intensity profile line scans across an individual granule in *aln²* brains showing overlap of XRP1 (blue) and ATF4 (red) fluorescence peaks. (c) Intensity profile line scans showing overlap of ATF4 (purple) and p62 (cyan) fluorescence peaks, consistent with colocalization within the same granule. (d) Cumulative distribution function (CDF) plot of Feret’s diameter of XRP1 (blue), ATF4 (red), and p62 (green) positive punctae in *aln*² brains, indicating a size distribution consistent with liquid-like condensates. (e, f) Representative confocal images of *aln²* (e) and *w¹¹¹⁸* (f) brains immunostained for XRP1 (cyan, e/f), Caprin (magenta, e′/f′), and dFMR1 (yellow, e″/f″), merged in (e‴/f‴). Colocalization of all three markers is evident in *aln*² but not wild-type brains. Scale bar, 20 µm. ( 4h’’’) and 5 µm in inset of fig 4a (5 µm scale bar is zoomed along with the insect to maintain the original proportionality and aspect ration of the zoomed inset and scale bar) Representative mRNA-FISH-IF images of *aln*² (g) and w¹¹¹⁸ (h) brains co-stained for XRP1 (cyan, g/h), polyA-mRNA (grey, g′/h′), and p62 (green, g″/h″), with merge (g‴/h‴). PolyA-RNA punctae colocalize with XRP1 and p62 in *aln*² but not wild-type brains. (i) Intensity profile line scan across an individual granule in *aln*² brain showing near-complete overlap of XRP1 (blue) and polyA-mRNA (red) fluorescence peaks, confirming co-compartmentalization of mRNA and the XRP1 transcription factor within the same condensate.

To quantify the extent of co-localization of these three markers, we performed colocalization analysis on individual granules in *aln*^2^ brains. Colocalization quantification revealed a high degree of overlap between XRP1 and ATF4 within individual punctae (**Extended fig. 3a**). Similarly, ATF4 and p62 showed substantial colocalization within the same condensates (**Extended fig. 3b**). These data suggest that XRP1, ATF4, and p62 are co-localized within the same cytosolic structures. Furthermore, line scan intensities across individual puncta (**Fig. 4b, c**) revealed peak intensities for XRP1, ATF4, and p62 overlapped, consistent with their colocalization to the same granules.

To assess the size distribution of these granules, we measured the Feret’s diameter of XRP1, ATF4, and p62-positive punctae and plotted their cumulative distributions (**Fig. 4d**). The majority of punctae fell within a diameter that is consistent with a population of liquid-like condensates^17,18^. To further assess the identity of these structures as potential RNP granules, we tested for the presence of established stress granule-associated RNA-binding proteins. Immunostaining of *aln*^2^ brains revealed colocalization of XRP1-positive punctae with both Caprin and dFMR1 (**Fig. 4e, e’, e’’, and merge in e’’’**), two RNA-binding proteins that mark stress granules in *Drosophila*^19,20^.

A key feature of RNP granules is sequestration of RNA, especially mRNA in the case of stress granules^6,21^. To directly test whether RNA is sequestered within these condensates, we performed mRNA fluorescence in situ hybridization combined with immunofluorescence (mRNA-FISH-IF) in *aln*^2^ and wild-type brains (**Fig. 4g-g’’).** Poly(A)-RNA signal was enriched in discrete cytosolic punctae in *aln*^2^ brains and colocalized with XRP1 and p62 (see merged image; **Fig. 4g’’’**), indicating compartmentalization of mRNA within these condensates. By contrast, wild-type brains showed diffuse mRNA distribution without detectable enrichment in granules (**Fig. 4h, h’,h’’; merged in h’’’**). To test whether the mRNA and XRP1 signals arose from spatially coincident structures, we performed intensity profile line scan analysis across individual punctae (**Fig. 4i)**. The XRP1 and polyA-RNA intensity profiles showed near-complete peak overlap, suggesting that mRNA is sequestered within the same granules together with XRP1. Taken together, these results establish that ER stress-induced condensates in *aln*^2^ brains are cytosolic RNP granules containing ATF4, XRP1, p62, Caprin, dFMR1, and polyA-RNA, molecular constituents similar to those found in SGs^19–21^.

To further assess the nature of these RNP granules, we treated head sections of *aln^2^ Drosophila* with hexanediol, known to dissolve protein condensates^22^. This treatment yielded partial dissolution of the granules and significant reduction of puncta number in the hexanediol group, consistent with a fluid-like granule nature (**Extended fig. 4**).

### Sequestration of ATF4 and XRP1 into RNP granules dampens their transcriptional output

Our previous work showed that cytosolic sequestration of ATF4 and XRP1 into RNP granules during sensory quiescence substantially dampens the output of these transcription factors. This is evident by (i) the lack of induction of canonical target genes despite elevated levels of both transcription factor and (ii) the diminished response to additional stress stimuli^15^. To test whether similar transcriptional suppression operates in the context of ER proteostasis disruption, we analysed RNAseq data (PRJNA1068665) from heads from *aln*^2^ mutants and wild-type controls.

Principal component analysis (PCA) showed clear separation between the transcriptional profiles of *aln^2^* and *w^11^*^18^ samples **(Fig. 5a)**. Visualization of differentially expressed genes by volcano plot showed both the upregulated and downregulated transcripts in *aln^2^* relative to wild type **(Fig. 5b)**. Functional enrichment analysis of the differentially expressed gene set revealed changes in metabolic and redox-related pathways, including enrichment for monooxygenase activity, heme binding, iron ion binding, and oxidoreductase activity (**Fig. 5d)**.

**Fig. 5:**
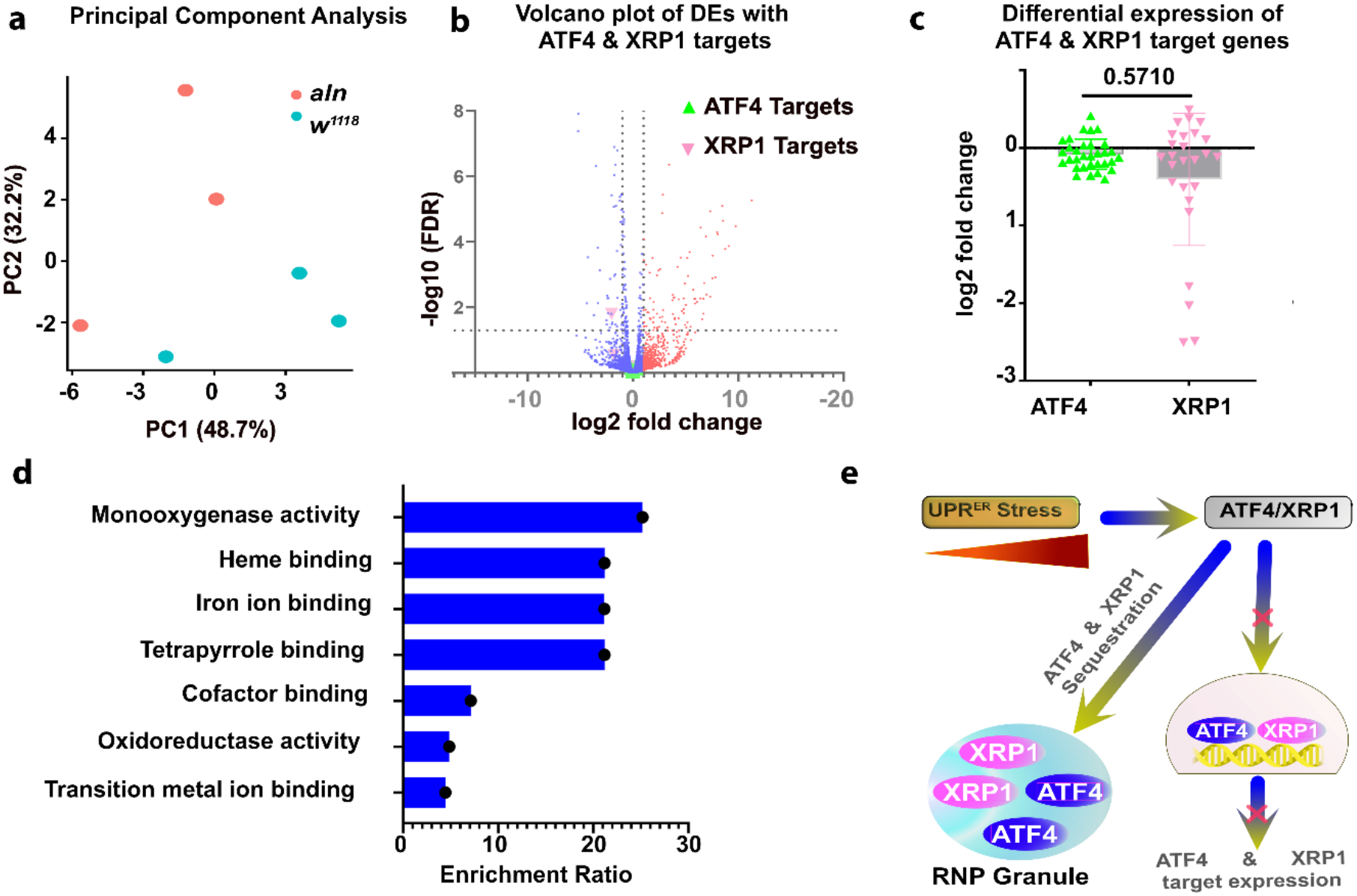
Cytosolic sequestration of ATF4 and XRP1 into RNP granules restrains their transcriptional output. (a) Principal component analysis (PCA) of transcriptomic profiles from *aln²* and *w¹¹¹⁸* heads (n = 3 biological replicates per group), showing separation of samples according to genotype and indicating distinct transcriptional signatures between conditions. (b) Volcano plot of differentially expressed genes (DEGs) in *aln²* versus *w¹¹¹⁸* heads. Green triangles indicate ATF4 target genes, whereas pink triangles indicate XRP1 target genes. Dashed lines represent significance thresholds (horizontal: FDR = 0.05; vertical: |log₂FC| = 1). ATF4 and XRP1 target genes cluster near the center of the plot, suggesting limited transcriptional activation despite stress conditions. (c) Distribution of differential expression values for ATF4 and XRP1 target genes shown as log₂ fold change. Both target gene sets remain centred near zero, indicating minimal overall transcriptional induction, with no significant shift in expression levels between groups. Median values and interquartile ranges are shown. (d) Functional enrichment analysis showing enrichment ratios of significantly overrepresented Gene Ontology (GO) molecular function categories among differentially expressed genes in *aln*² heads (FDR < 0.05). Enriched categories indicating alterations in metabolic and redox-associated pathways. (e) Proposed model illustrating transcriptional dampening of ATF4 and XRP1 target genes through cytosolic sequestration of the effector transcription factors ATF4 and XRP1 into RNP granules. Under UPR^ER^, ATF4 and XRP1 become sequestered into granules, thereby limiting their nuclear availability and restricting downstream transcriptional activation of target genes.

Notably, previously established target genes of either transcription factors (ATF4 and XRP1)^23–27^ were not among the significantly or strongly changed transcripts, instead clustering near the center of the volcano plot (**Fig. 5b**). To directly quantify the transcriptional response of ATF4 and XRP1 target genes, we compared the log^2^ fold change distributions of ATF4 and XRP1 targets between *aln*^2^ and *w^1118^* heads **(Fig. 5c**). The log^2^FC distribution of ATF4 target genes was narrow and centred near zero, indicating minimal transcriptional activation despite elevated ATF4 protein levels. XRP1 target genes showed a broader distribution with a trend toward negative values (mean log^2^FC = −0.41 vs −0.08 for ATF4 targets), consistent with mild transcriptional repression rather than induction. This difference did not reach statistical significance (p = 0.069, unpaired t-test with Welch’s correction), but the directional trend is consistent with our earlier observations of XRP1 target genes being similarly restrained upon loss of visual input in *norpA* flies^15^. Taken together, these transcriptomic data indicate that the cytosolic sequestration of ATF4 and XRP1 into RNP granules effectively restricts their ability to drive downstream transcriptional programs, even in the context of active, pS50-eIF2α-dependent ISR signalling triggered by ER proteostasis disruption. A model summarizing this mechanism is shown in (**Fig. 5e**).

### UPR^ER^ stress-linked RNP granules are conserved in mice and a human diseases-associated mutation

To test whether the link between ER proteostasis disruption and brain-wide RNP granule formation is conserved in mammals, we examined the hippocampus of mice carrying mutations in the mammalian *Fic* orthologue *FicD*. We used three genetic models: (i) heterozygous *FicD* knockouts (*FicD*^+/−^), (ii) homozygous *FicD* knockouts (*FicD*^−/−^), and (iii) *FicD*^R371S^ a previously established pre-clinical murine model for neonatal diabetes^28^ based on a point mutant that disrupts the human FICD deAMPylation activity ^25^. These models collectively allow us to assess the consequences of loss of Fic-mediated BiP regulation on brain proteostasis.

Immunostaining of hippocampal sections for ATF4 and p62 revealed a consistent increase in cytosolic punctae in all three mutant groups compared to wild-type controls **(Fig. 6d-g, quantified in 6h,i).** *FicD*^+/−^, *FicD*^−/−^, and *FicD*^R371S^ mice each displayed elevated cytosolic ATF4 and p62 punctae (**Fig. 6 e”’-g”’**). By contrast, wild-type controls showed minimal cytosolic punctae of either marker (**Fig. 6 d”’**). These findings demonstrate that disruption of Fic-mediated ER proteostasis in the mammalian brain is sufficient to trigger RNP granule formation in the hippocampus. The similarity of responses to disrupted *fic* function in *Drosophila* and mammals indicates that the coupling between ER proteostatic disruption and CSPR-like granule formation in the brain represents a fundamental and evolutionarily conserved stress-response mechanism.

**Fig. 6:**
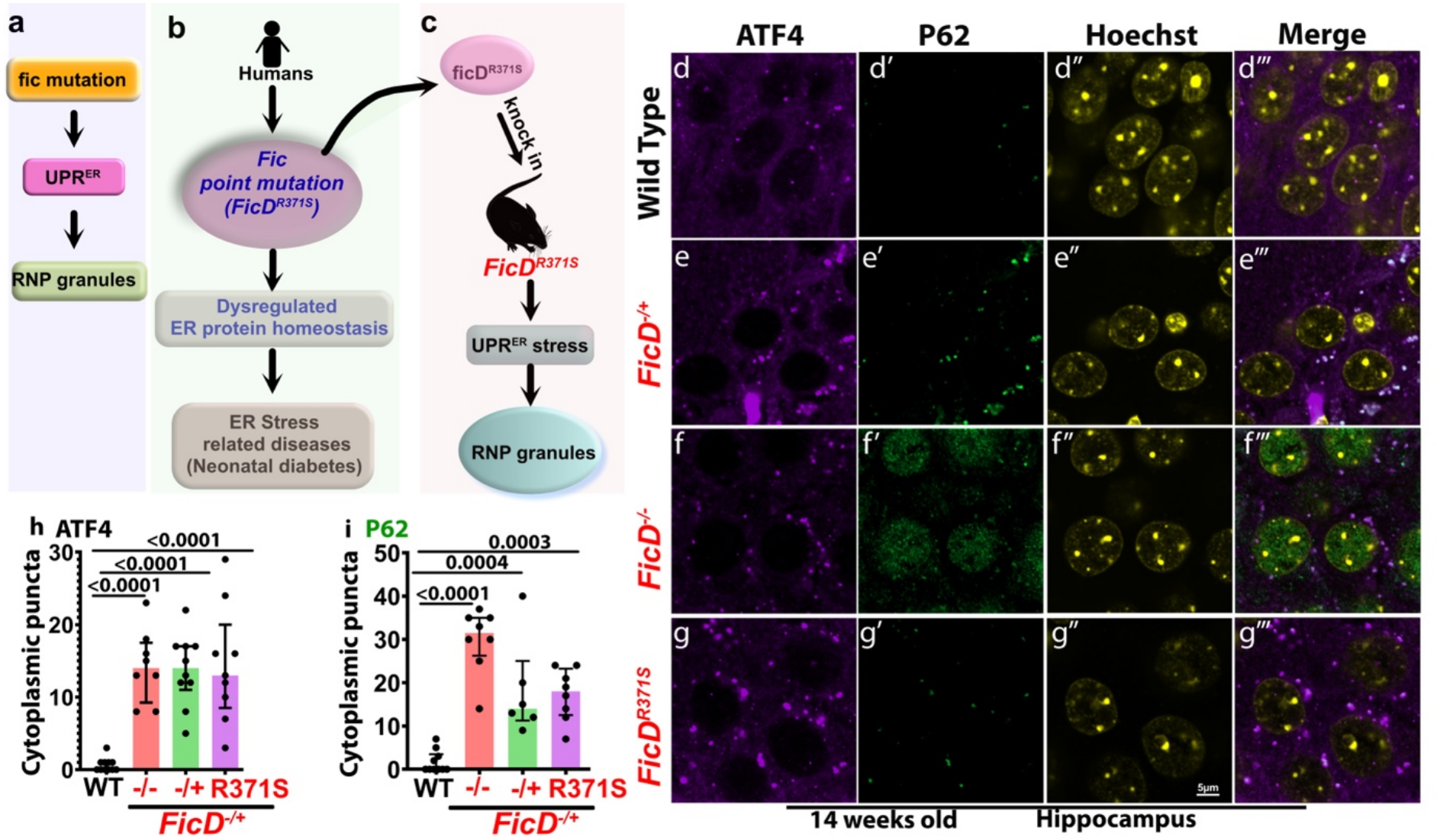
ER proteostasis disruption induces ATF4 and p62 granules in the mouse hippocampus. (a-c: Schematic model describing the development of RNP granules via UPR^ER^ and conservation of this phenomenon from mouse to humans) (a) Schematic describing *Fic* mutation induced RNP granule formation. (b) Human disease associated point mutation leading to dysregulated ER proteostasis and disease. (c) Human disease associated mutation, *FicD^R371S^* knock in mouse generation leading to UPR^ER^ stress and development of RNP granules (d) Representative confocal images of hippocampal sections from wild-type (d, d’, d’’, and merge in d’’’), *FicD^+/−^* (e, e’, e’’, and merge in e’’’*, FicD^−/−^* (f, f’,f’’and merge in f’’’), and *FicD^R371S^* ( g, g’, g’’, and merge in g’’’) point mutant mice, immunostained for ATF4 (magenta), and p62 (green). Cytosolic ATF4 and p62 punctae are evident in all three mutant groups but absent in wild-type controls (quantified in h and i for ATF4 and p62 respectively). Scale bar, 5 µm in g’’. Same for (d-g). All mutant groups show increased cytosolic ATF4 and p62 punctae compared to wild-type controls, with the strongest response in homozygous *FicD^−/−^* knockouts and the *FicD^R371S^* point mutant. Data are pooled from 11 sections from 3 mice for for *WT, 10 sections from 2 mice* for *FicD^+/−^, 8 sections from 2 mice* for *FicD^−/−^,* and 9 sections from 2 mice for *FicD^R371S^*.

FAM69C/DIPK1C is a human calcium-dependent kinase that rescued the *aln^2^* phenotype in *Drosophila*^13^ (**Extended Fig. 2**). To test whether, like *Drosophila* Aln, mammalian *Dipk1c* is involved in proteostasis regulation, we examined *Dipk1c* knockout mice (Extended **Fig. 5**). Immunostaining for ATF4 and p62 of hippocampus sections from *Dipk1c^-/^*^-^ mice showed a significant increase in the cytosolic granules compared to the wild type controls (**Fig. 7a-c, quantified in d-e**). Unlike *FicD* heterozygous, in *Dipk1c^+/-^* only p62 showed statistically significant difference but not ATF4. These data indicate that DIPK1C, similar to FICD, is implicated in the proteostasis regulation and their loss of function triggers CSPR granule formation in the hippocampus.

**Fig. 7:**
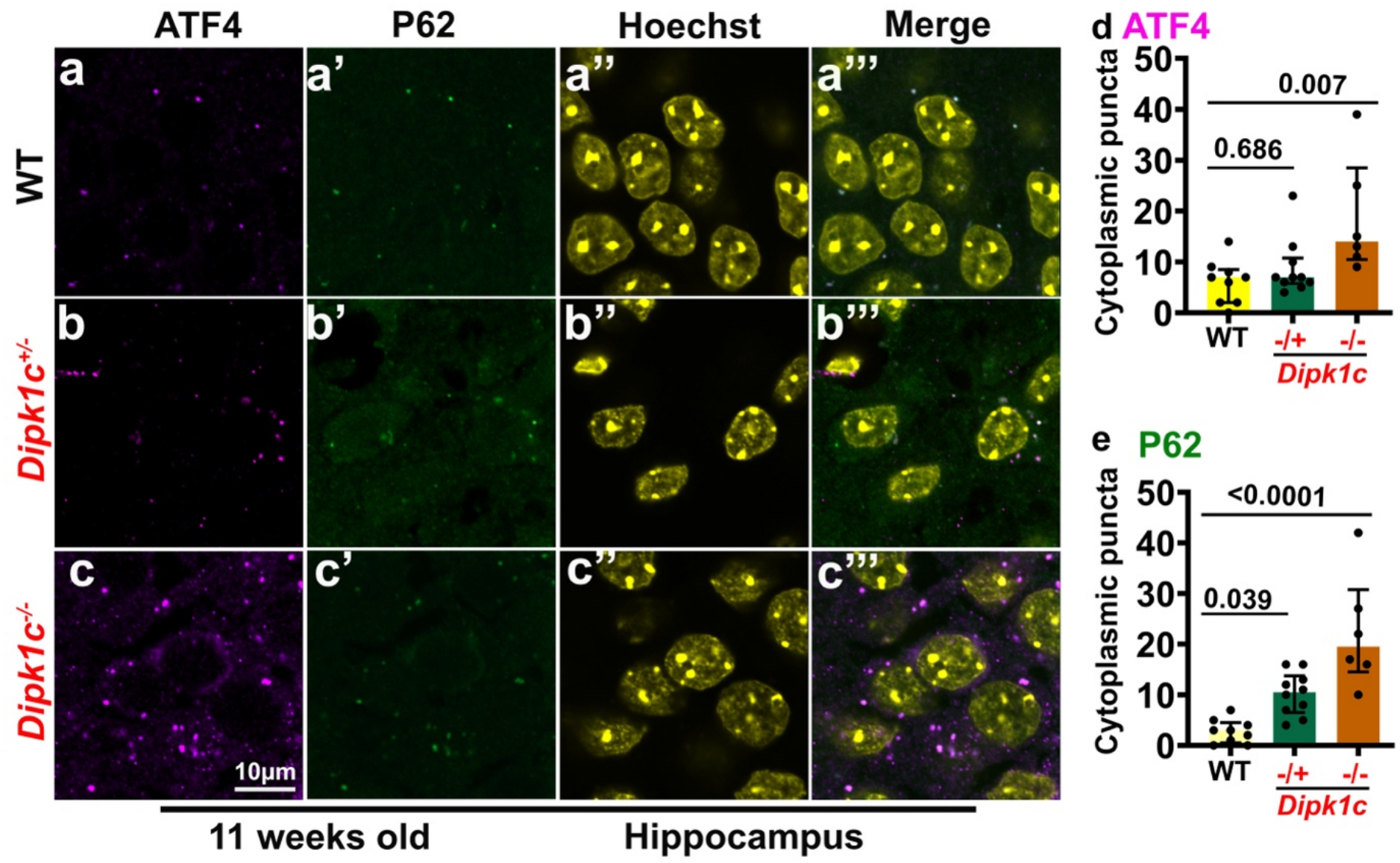
ER proteostasis disruption induces ATF4 and p62 granules in the *DIPK1C* hippocampus. (a–c’’’) Representative confocal images of hippocampal sections from wild type (a), *Dipk1c ^⁺/⁻^* (b), and *Dipk1c ^⁻/⁻^* (c) mice, immunostained for ATF4 (magenta) and p62 (green). Cytosolic ATF4 and p62 punctae are evident in both heterozygous and homozygous *Dipk1c* mutants (b, b’, c, c’) but largely absent in wild-type (a, a’) controls. Scale bar in (c), 10 µm and same for (ac’’’). (d - e) Quantification of cytosolic ATF4 (d) and p62 (e) punctae per hippocampal section across the indicated genotypes (N=9 sections from 2 mice for WT, 10 sections from 6 mice for *Dipk1c ^⁺/⁻^,* and 5 sections from 2 mice for *Dipk1c ^⁻/⁻^*). Bar graphs show median with interquartile range. Statistical significance was determined by one-way ANOVA followed by Tukey’s test for multiple comparisons; p values are indicated in the graph. Sample sizes are reported as the number of mice analyzed over the total number of brain sections quantified (mice/sections).

## Discussion

Our study uncovered a new conserved regulatory node of ISR which is engaged under chronic proteostasis stress: the formation of ATF4-positive RNP granules. They form downstream of the eIF2α node and dampen the ATF4/XRP1 responses, that otherwise may trigger cell death under chronic conditions. The canonical model of the UPR^ER^ pathway describes two distinct outcomes: the restoration of proteostasis upon short-term protein folding stress and, upon sustained chronic ER stress, the activation of pro-apoptotic targets with the ultimate commitment to cell death^1,2,4^. Yet in many physiological and disease contexts, organisms endure prolonged protein folding stress without catastrophic cell loss^2,29^. Our findings offer a mechanistic resolution to this paradox.

ISR-induced sequestration of RNAs and RNA-binding proteins to phase-separated compartments, like stress granules (SG), is a well-studied stress response as cells temporarily restrain protein translation and turnover^4,6,21^. Similar to previous observations of UPR^ER^-induced RNP granules^30^, we detected sequestered RNAs and canonical SG proteins like Caprin, dFMR1, and p62. This theme is functionally extended by sequestration of the transcription factors ATF4 and XRP1 to the CSPR-linked RNP granules. CSPR-linked RNP granules appear closely related to SGs induced during chronic stress. However, our findings indicate a critical distinction. Classical SG, assembled around G3BP, are viewed as transient and largely passive RNA repositories^6,21^. Their persistent accumulation is generally considered pathological, associated with the seeding of protein aggregates linked to Amyotrophic lateral sclerosis (ALS), Frontotemporal dementia (FTD), and Alzheimer’s disease (AD)^6,31^. The CSPR-linked RNP granules, on the other hand, are functionally distinct. Our observations of functional consequences of RNP granule manipulation are limited but suggest an important function of dampening the cellular consequences of prolonged proteostasis dysregulation. Specifically, the CSPR-linked RNP granules described here actively restrain the nuclear activity of ATF4 and XRP1, preventing their sustained transcriptional output that otherwise can engage apoptotic programs. The conserved nature of CSPR-linked RNP granules suggests a direct regulatory interaction with the ISR network.

The importance of maintaining protein homeostasis in the secretory system is underscored by the multitude and diversity of conserved protective mechanisms. Within the lumen of the ER, the Fic/BiP regulatory interplay operates to adjust BiP activity as an upstream regulatory layer responsive to the level of misfolded proteins. Mutations interfering with the regulated AMPylation and deAMPylation of BiP have been linked to diabetes and neuronal dysfunction^11,12,16,28,32^ stressing the importance of this pathway in cells with high and dynamically changing secretory loads, such as pancreatic cells or neurons.

If the Fic/BiP rheostat^11,33^ is insufficient to restore homeostasis, three distinct downstream arms of the UPR^ER^ are engaged through activation of IRE1, ATF6 and PERK, each with complex involvements with other stress pathways^34^. For example, the main substrate for the activated PERK kinase is eIF2α, a target shared with three other stress-related kinases: HRI activated by low heme levels, GCN2 responsive to amino acid deprivation, and PKR a double stranded RNA sensor^4^. On the one hand, this convergence at eIF2α is a remarkable evolutionary solution that allows a single molecular node to coordinate responses to fundamentally different upstream insults^3^, including the pause of global translation and the preferential translation of a subset of transcripts, including ATF4 and XRP1^35^. On the other hand, such a “one-size fits all” mechanism may require fine-tuning by additional layers of regulation.

Our data suggest one such additional regulatory layer in the form of ATF4/XRP1-sequestered granules as part of the broad UPR^ER^ and ISR axis under chronic stress. Dependence of the CSPR-linked granules on eIF2α phosphorylation places them downstream of the eIF2α node within the established ISR framework. We do not yet know the mechanisms that steer the elevated ATF4 levels downstream of chronically phosphorylated eIF2α towards confinement in CSPR-linked granules as opposed to active transcription leading to cell death. The mechanisms maybe specific for different cell types or dependent on the duration or the subcellular nature of the stress signal. A simple model may suggest CSPR-linked granules as a response to intermediate levels of stress, and only further increased UPR^ER^ to be sufficient to trigger cell death. Our data argue, however, against such a model as we observed that upon formation of CSPR-linked granules further responses to additionally increased UPR^ER^ stress are dampened^15^. Thus, future studies are needed to decipher the stress patterns and conditions that favor formation of CSPR-linked granules downstream of phosphorylated eIF2α.

UPR^ER^-induced RNP granules characterized by the inclusion of ATF4 and p62 are not restricted to flies as we observed equivalent RNP granules in the hippocampus of mice with *fic* or *aln* mutations interfering with UPR^ER^ regulation. Similarly, in our previous study of blind mice, we observed such granules in the hippocampus and also the thalamus^15^, indicating that other brain regions have the potential for CSPR-linked granule formation. For quantification of these effects in different mouse models we focused on the hippocampus because of its particular clinical significance. It is among the first brain regions to exhibit pathological protein accumulation and degeneration in AD and related dementias^36,37^. Furthermore, hippocampal neurons are highly sensitive to disruptions in proteostasis and stress-response pathways^2,38^. The observation that granules positive for ATF4 and p62 form in the hippocampus of *FicD^-/-^* mutant mice, even in the *FicD^-/+^* heterozygous state, suggests that the threshold for CSPR induction may be low in the mammalian brain, and that even partial disruption of Fic-mediated ER proteostasis is sufficient to engage this regulatory mechanism.

*FicD* mutation-triggered proteostasis stress in humans has been implicated in neonatal diabetes^16^. Strikingly, we find that the same *FicD^R371S^* mutation in a mouse^28^ triggered RNP granule formation in the hippocampus. This raises the question of whether chronic, subclinical ER proteostatic stress, as might occur in ageing, diabetes, or early neurodegenerative disease, routinely engages CSPR as an adaptive buffer and whether failure of this buffer contributes to eventual cell loss.

Protein misfolding and the resulting proteostasis collapse are shared early events in a remarkably wide range of neurodegenerative diseases, including AD, Parkinson’s disease, ALS, and Huntington’s disease^2,39^. In each of these conditions, the UPR^ER^ is chronically activated, yet cells often survive for years or decades^29^. The canonical UPR^ER^ model, which culminates in CHOP-mediated apoptosis under persistent stress, does not satisfactorily explain this prolonged survival. Our data suggest that CSPR-linked RNP granule formation might offer an explanation: a post eIF2α regulatory layer that actively dampens the transcriptional consequences of chronic ISR activation, thereby extending the window of cellular resilience to chronic stress. Our work reveals that survival under chronic brain proteostatic stress is not simply a matter of sub-threshold ISR activation failing to trigger apoptosis, but involves an active, membraneless organelle-level partitioning mechanism that restrains the stress response from reaching lethal thresholds. The conservation of this event from flies to mammals along with its direct link to a central stress regulatory node of the cell, eIF2α phosphorylation, supports our view of CSPR being a general broadly employed physiological stress response of cells.

## Acknowledgments

We thank Dr. Prabhaker Yadav, Mr. Ankush Kumar Das for helpful comments on the manuscript. We are grateful to Guoxue Wang for technical assistance with some of staining experiments. We thank Drs. Hyung Don Ryoo and Joseph M. Bateman, and the Developmental Studies Hybridoma Bank at The University of Iowa for antibodies and the Bloomington *Drosophila* Stock Center (NIH P40OD018537). We thank the UCSD Transgenic Mouse Core Facility, particularly Jun Zhao and Ella Ekothari, as well as Dr. Jack Dixon for the generation of the FAM69C CRISPR knockout mouse strain. We also thank the UT Southwestern McDermott center Next Generation Sequencing Core along with the McDermott Center Bioinformatics lab for our mRNAseq experiments and genotyping.

## Funding

ANRF/ECRG/2025/001001/LS (SS)

ANRF-NPDF/PDF/2025/001151(HA)

Funding KO Welch Foundation grant I-1561 (KO), Once Upon a Time…Foundation (KO), National Institutes of Health Grant R35 GM134945 (KO)

## Author contributions

Conceptualization: SS, HK

Methodology: SS, HK, KJW, AC, HA, NS, NZ

Investigation: SS, HA

Funding acquisition: HK, KO, SS

Supervision: SS, HK, KO

Writing – original draft: HA, SS

Writing – review & editing: SS, HK, HA, KO, AC, KJW

## Data and materials availability

All data are available in the main text or the supplementary materials.

---

**Extended Figure 1:**
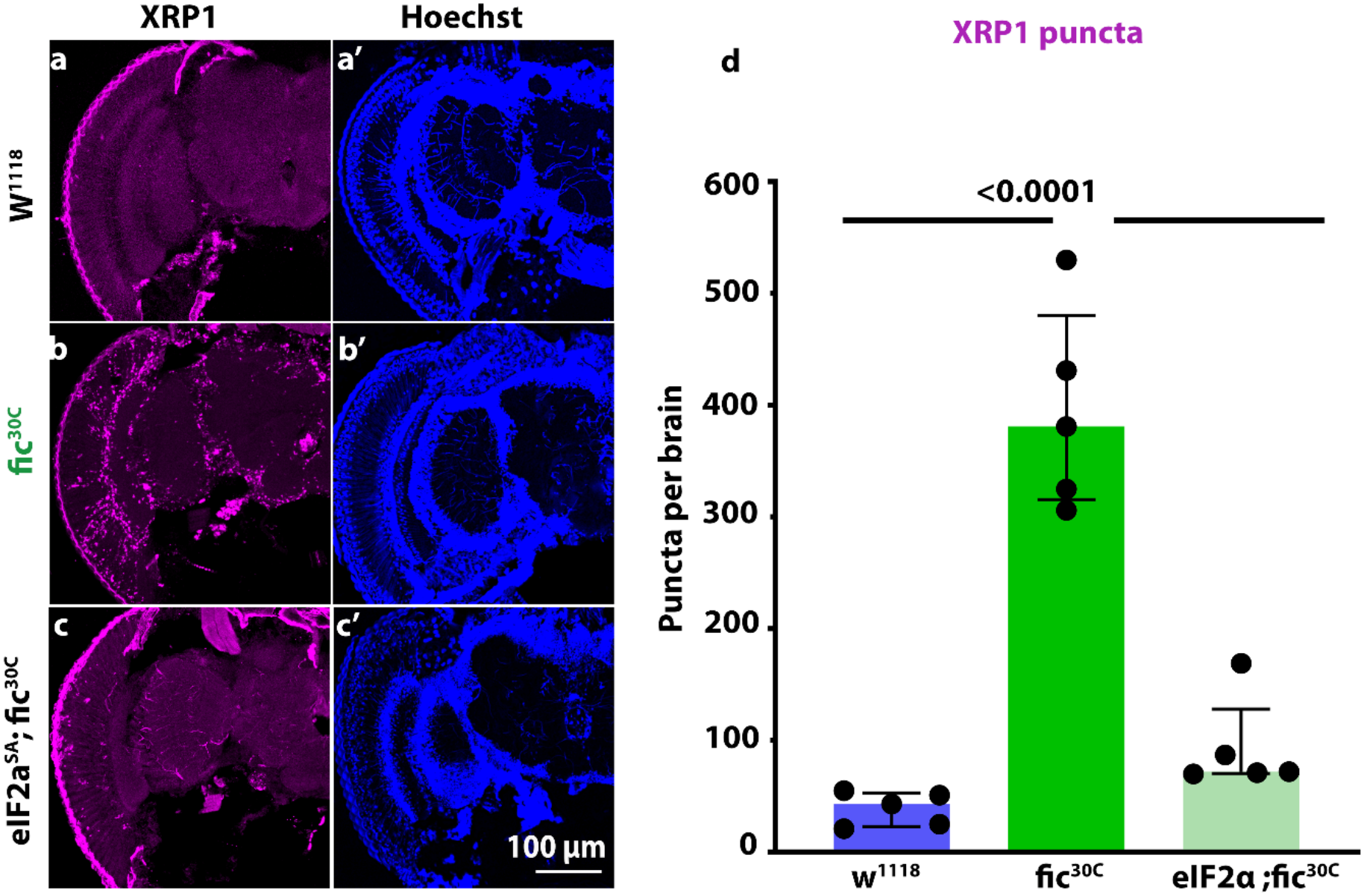
**eIF2α phosphorylation is required for CSPR granule formation in *fic³⁰ᶜ* mutants**. (a–c′) Representative confocal images of adult *Drosophila* head cryosections immunostained for XRP1 (magenta) in *w¹¹¹⁸* (a, a′), *fic³⁰ᶜ* (b, b′), and *eIF2α^S50A^; fic³⁰ᶜ* double mutants (c, c′). Brain-wide XRP1 punctae are elevated in *fic³⁰ᶜ* mutants and reduced to near wild-type levels in *eIF2α^S50A^; fic³⁰ᶜ* double mutants. Scale bar, 100 µm in c’ and same for a-c. (d) Quantification of XRP1 punctae per brain across the indicated genotypes. Bar graph shows median with interquartile range; n = 5. Statistical significance was determined by one-way ANOVA followed by Tukey’s test for multiple comparisons; p values are indicated in the graph.

**Extended figure 2:**
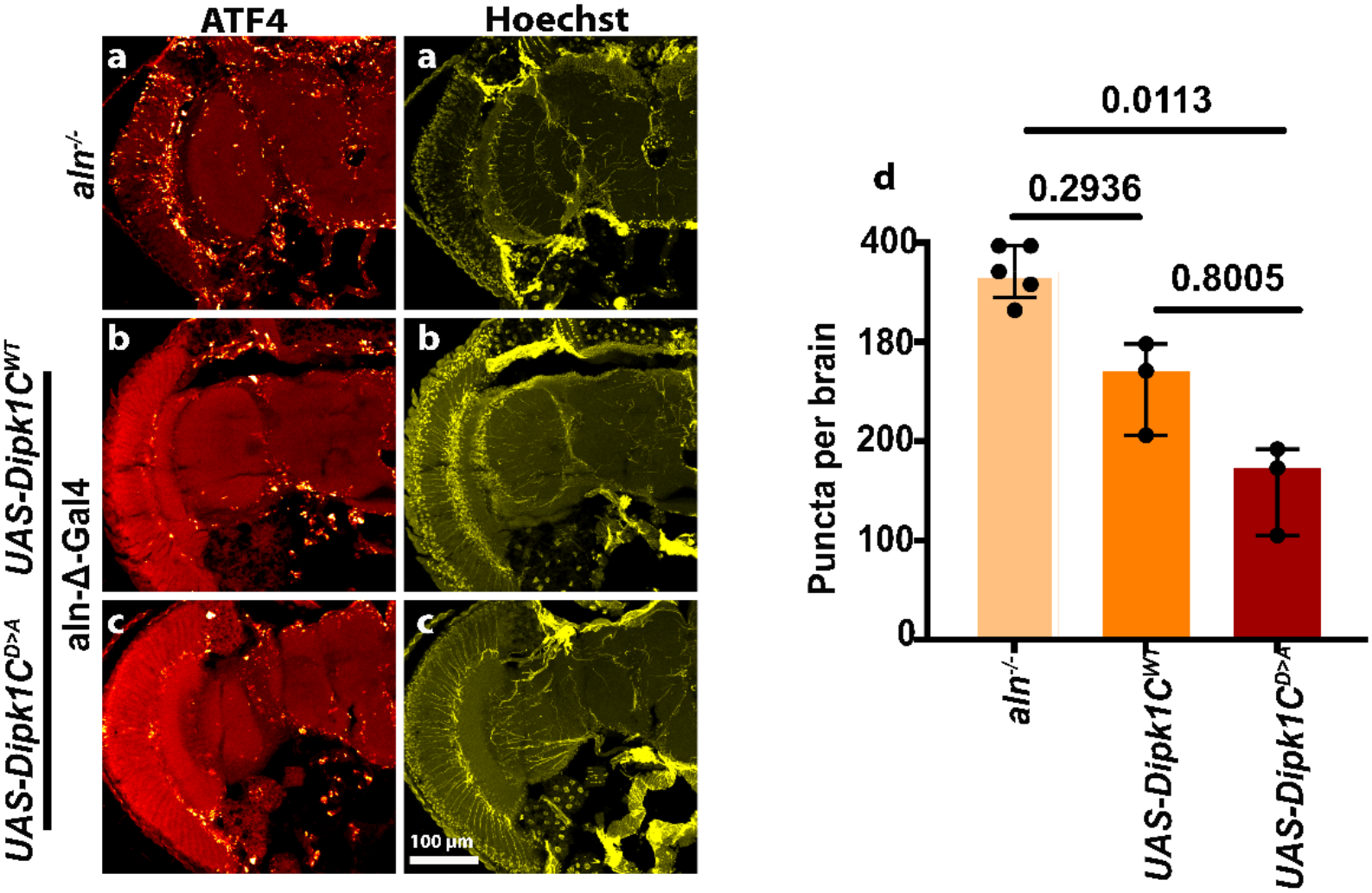
Human Dipk1c rescues the *aln*^2^ phenotype, CSPR-linked granules independently of kinase activity. (a–c′) Representative confocal images of adult *Drosophila* head cryosections stained for ATF4 (red) and Hoechst (yellow) in *aln* mutants (a, a′), *aln* mutants expressing wild-type human Dipk1c (UAS-Dipk1c^WT^; *aln*-Δ-Gal4) (b, b′), and *aln* mutants expressing the kinase-dead human Dipk1c^D297A^ mutant (UAS-Dipk1c^D>A^; aln-Δ-Gal4) (c, c′). (d–f**’**) Representative confocal images of the same genotypes immunostained for XRP1 (magenta): Aln (d), UAS-Dipk1c^WT^; aln-Δ-Gal4 (e), and UAS-Dipk1c^D>A^; aln-Δ-Gal4 (f).Hoechst in d’, e’, and f’ for aln⁻/⁻, UAS-Dipk1c^WT^; aln-Δ-Gal4, and UAS-Dipk1c^D>A^; aln-Δ-Gal4 respectively. Brain-wide XRP1 punctae are abundant in aln⁻/⁻ mutants and reduced upon expression of either wild-type or kinase-dead human Dipk1c, indicating that the rescue is independent of Dipk1c kinase activity. Scale bar, 100 µm.

**Extended figure 3:**
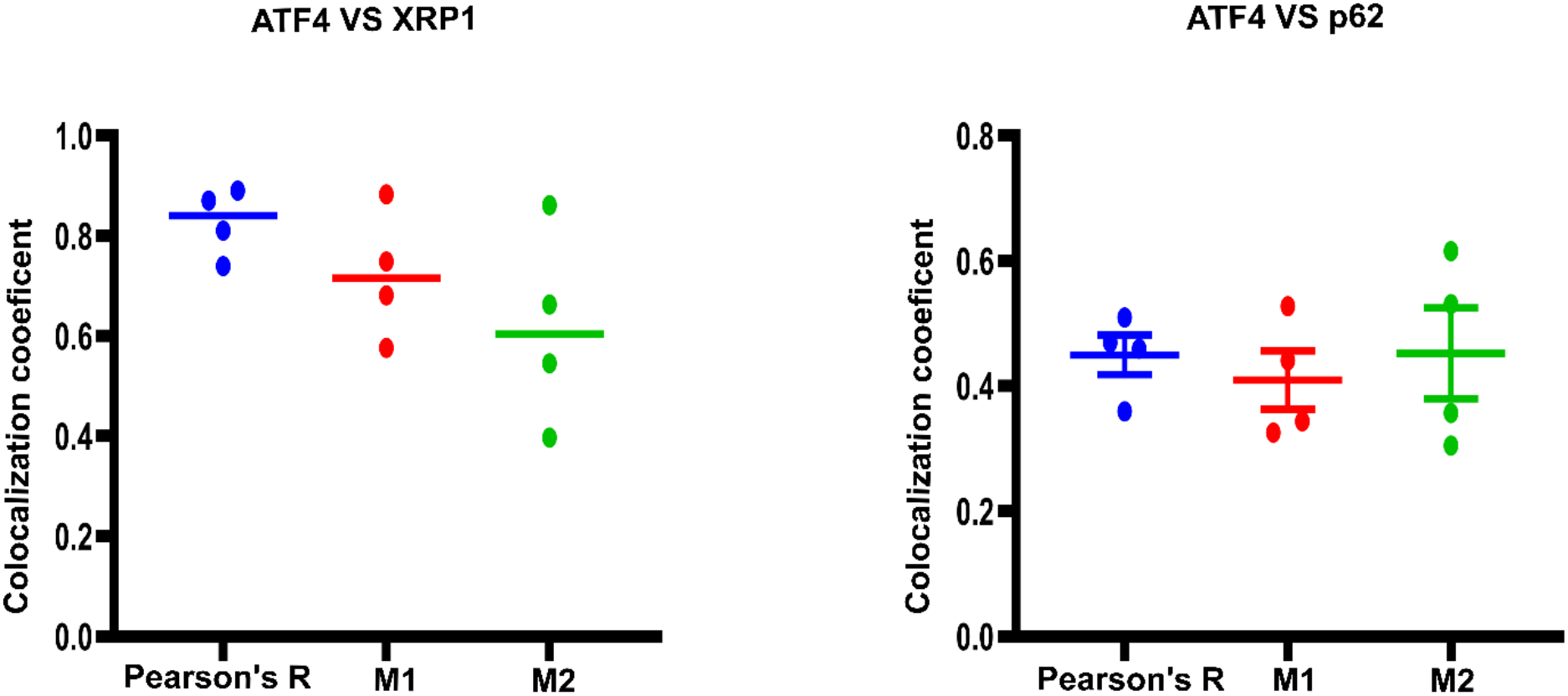
Quantitative colocalization analysis of CSPR-linked granule markers in *aln*² brains. Pairwise colocalization within individual granules was quantified in aln² adult brains using the Coloc2 plugin in ImageJ with Costes automatic thresholding. (a) Colocalization between XRP1 and ATF4, showing Pearson’s correlation coefficient and Manders’ coefficients (M1, M2). XRP1 and ATF4 show a high degree of overlap within individual punctae. (b) Colocalization between ATF4 and p62, showing Pearson’s correlation coefficient and Manders’ coefficients (M1, M2), consistent with substantial colocalization of the two markers within the same condensates. For both panels, each data point represents one brain (n = 4); bars indicate median with interquartile range. Costes randomization confirmed that the observed colocalization significantly exceeded chance in all samples (Costes randomization significance value is ≥ 0.99)

**Extended figure 4:**
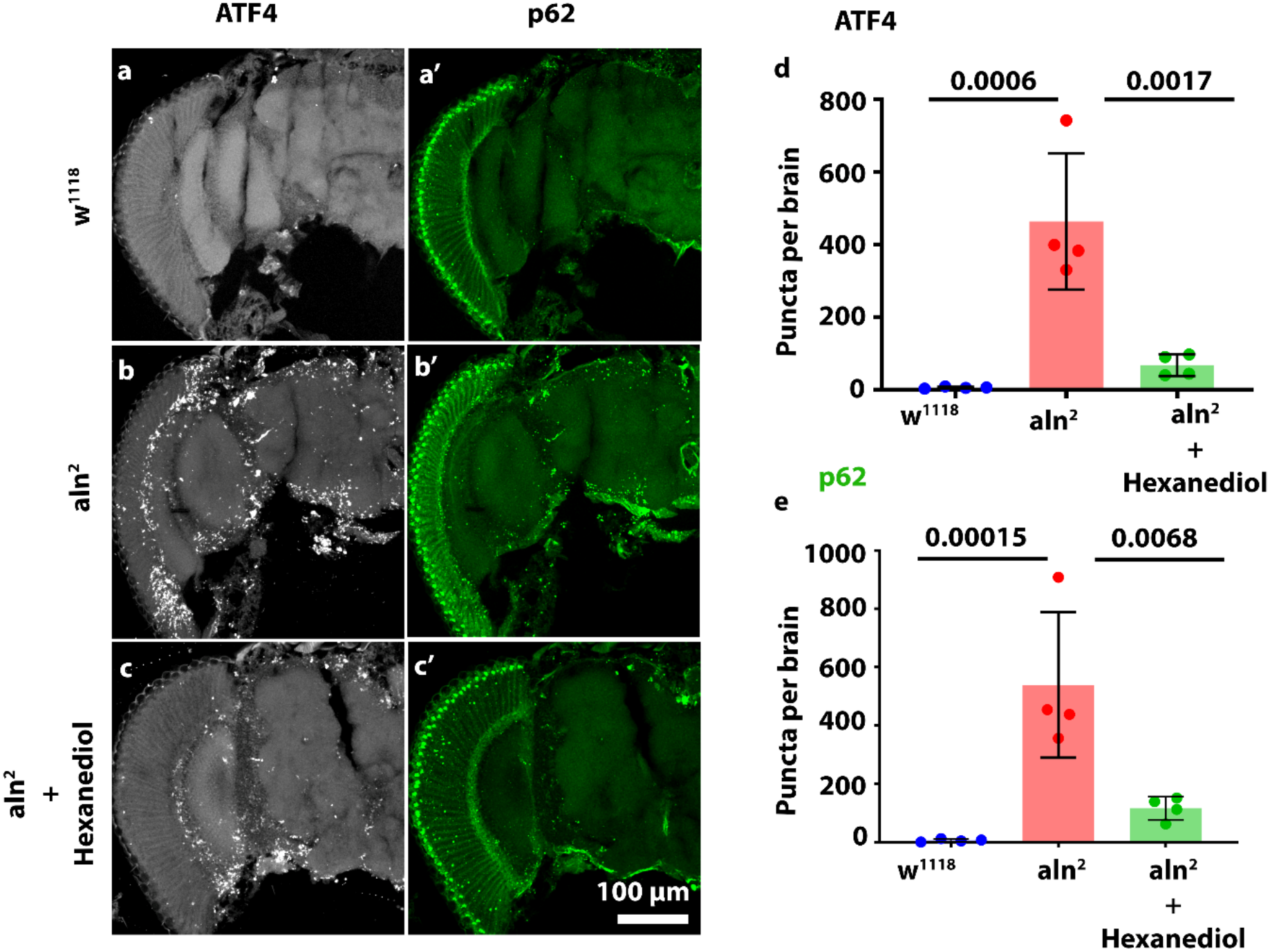
**Hexanediol treatment dissolves CSPR-linked granules in *aln*^2^ brains**. (a–c′) Representative confocal images of adult Drosophila head cryosections immunostained for ATF4 (grey) and p62 (green) in *w*¹¹¹⁸ (a, a′), *aln*² (b, b′), and aln² sections treated with 1,6-hexanediol (c, c′). ATF4- and p62-positive punctae are abundant in untreated *aln*² brains but markedly reduced following hexanediol treatment, while remaining absent in *w*¹¹¹⁸ controls. Scale bar, 100 µm. (d, e) Quantification of ATF4 (d) and p62 (e) punctae per brain across the indicated genotypes. Both markers show a significant reduction in punctae number in the hexanediol-treated group relative to untreated *aln*² brains, indicating partial dissolution of the granules. Bar graphs show median with interquartile range; data pooled from independent experiments, n = 4. Statistical significance was determined by one-way ANOVA followed by Tukey’s test for multiple comparisons; p values are indicated in each graph.

**Extended figure 5:**
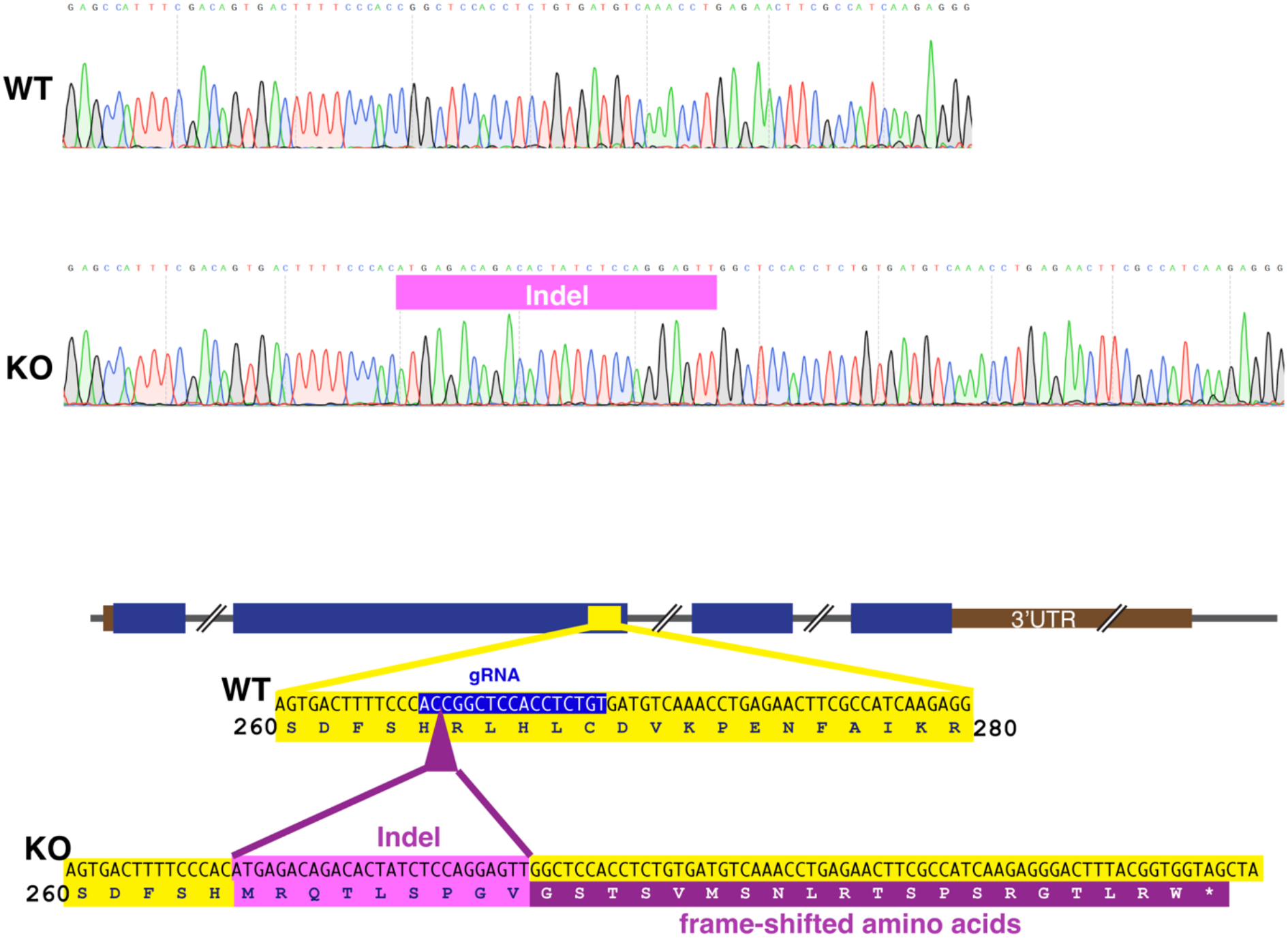
**Generation of FAM69C CRISPR mutant mouse**. 27bp insertion with a 1 bp deletion resulting in frame shift deleting all aa after His264. This results in the insertion of 29 unrelated amino acids and a premature stop codon. The deletion eliminates the metal binding elements of the DIPK1C kinase domain including Asp288 equivalent to Asp297 which is necessary in hum Dipk1C for kinase activity*^13^*.

## Methods

### Key Resources Table

| **Antibodies** |  |  |  |  |
| **Reagent type (species) or resource** | **Designation** | **Source or reference** | **Identifiers** | **Additional information** |
|---|---|---|---|---|
| antibody | anti-ATF4 (mouse monoclonal) | Proteintech Group, Inc. | Cat# 60035-1-Ig; RRID: AB_2058600 | 1:500 (IHC) |
| antibody | anti-Crc/ATF4 (rat polyclonal) | Gift from Dr. Joseph Bateman, King's College London |  | 1:2000 (IHC) |
| antibody | anti-XRP1 (guinea pig polyclonal) | Gift from Dr. Hyung Don Ryoo, NYU |  | 1:1000 (IHC); 1:500 (FISH-IF) |
| antibody | anti-p62/SQSTM1 (rabbit polyclonal) | Proteintech Group, Inc. | Cat# 18420-1-AP; RRID: AB_10694431 | 1:200 (IHC) |
| antibody | anti-Ref(2)P (rabbit polyclonal) | Shekhar et al. 2025 | Peptide PRTEDPVTTPRSTQ; raised and affinity-purified (Genemed Synthesis) | 1:3000 (IHC) |
| antibody | anti-Caprin (rabbit polyclonal) | Gift from Dr. Ophelia Papoulas, UT Austin |  | 1:500 (IHC) |
| antibody | anti-dFMR1 (mouse monoclonal) | Developmental Studies Hybridoma Bank (DSHB) | RRID: AB_528252 | 1:500 (IHC) |
| antibody | Alexa Fluor 488 / 568 / 647 secondary antibodies (goat anti-mouse, anti-rabbit, anti-guinea pig, anti-rat) | ThermoFisher Scientific | Various (see manufacturer) | 1:500 (IHC) |
| other | Hoechst 33342 (nuclear stain) | ThermoFisher Scientific |  | 1:4000 |
| other | 5'-Cy3-labeled Oligo-dT(30) probe | Integrated DNA Technologies (IDT) / custom |  | 1 ng/µl (mRNA-FISH) |
| **Experimental models: *Drosophila melanogaster* stocks** |  |  |  |  |
| **Reagent type (species) or resource** | **Designation** | **Source or reference** | **Identifiers** | **Additional information** |
| genetic reagent (*D. melanogaster*) | *w*<sup>1118</sup> | Bloomington Drosophila Stock Center | BDSC:3605; RRID:BDSC_3605 | wild-type control |
| genetic reagent (*D. melanogaster*) | *aln*<sup>2</sup> | Shekhar et al. 2023 | FBxx (allnighter null allele) | loss of function |
| genetic reagent (*D. melanogaster*) | *fic*<sup>30C</sup> | Moehlman et al. 2018 | CRISPR/Cas9-generated null allele | loss-of-function |
| genetic reagent (*D. melanogaster*) | *BiP*<sup>T366A</sup> | Moehlman et al. 2018 | CRISPR/Cas9-generated point mutant |  |
| genetic reagent (*D. melanogaster*) | *w*[\*], eIF2α*S50A*-3xP3DsRed | Shekhar et al. 2025 |  | abolishes eIF2α S50 phosphorylation |
| genetic reagent (*D. melanogaster*) | gAln (genomic aln transgene) | Shekhar et al. 2023 |  | rescue construct |
| genetic reagent (*D. melanogaster*) | aln-Δ-Gal4 | Shekhar et al. 2023 | *aln* endogenous promotor driven Gal4 expression knock-in | driver |
| genetic reagent (*D. melanogaster*) | UAS-Dipk1c*WT* | Shekhar et al. 2023 | human Dipk1c (wild-type) transgene | rescue |
| genetic reagent (*D. melanogaster*) | UAS-Dipk1c*D297A* | Shekhar et al. 2023 | kinase-dead human Dipk1c transgene | rescue |
| **Experimental models: mouse lines** |  |  |  |  |
| **Reagent type (species) or resource** | **Designation** | **Source or reference** | **Identifiers** | **Additional information** |
| strain (Mus musculus) | C57BL/6J (wild-type control) | The Jackson Laboratory | RRID:IMSR_JAX:000664 | age-matched control |
| strain (*Mus musculus*) | *FicD*+/− (heterozygous knockout) |  |  |  |
| strain (*Mus musculus*) | *FicD*−/− (homozygous knockout) |  |  |  |
| strain (*Mus musculus*) | *FicD<sup>R371S</sup>* knock-in | Casey et al. 2025 |  | pre-clinical neonatal diabetes model |
| strain (*Mus musculus*) | *Fam69c<sup>+/+</sup>* | This manuscript. |  | Littermate wild-type control for FAM69C mice. |
| strain (*Mus musculus*) | *Fam69c*+/− | This manuscript. |  | Heterozygous FAM69C KO littermates. |
| strain (*Mus musculus*) | *Fam69c*−/− | This manuscript. |  | Homozygous FAM69C KO littermates. |
| **Software and algorithms** |  |  |  |  |
| **Resource** | **Designation / version** | **Source** | **Identifier** | **Notes** |
| software | ImageJ / Fiji | NIH | RRID:SCR_002285 | punctae quantification, line scans, colocalization, image processing. |
| software | Coloc2 plugin (Fiji) | Fiji | RRID:SCR_002285 | Costes thresholding; Pearson's / Manders' |
| software | GraphPad Prism 10.3.1 | GraphPad | RRID:SCR_002798 | statistics, CDF plotsl, bar plots |

### Ethics statement

This study does not involve human experiments. The Institutional Animal Care and Use Committee of the University of Texas Southwestern Medical Center approved all experiments performed with mice.

### Fly rearing conditions

Flies were reared on standard molasses food at room temperature and maintained in 5 cm vials with no more than 30 flies per vial. All flies were aged 3–5 days, and head dissections were performed between 1 PM and 4 PM.

### Mouse lines and husbandry

Mice were bred and maintained at the University of Texas Southwestern Medical Center on a 12 h:12 h light–dark cycle at 40–60% humidity, with food and water available ad libitum. Age-matched wild-type mice or littermates served as controls. Both male and female mice were used in each study, and brain samples were collected between 1 PM and 4 PM.

### Generation of FAM69C knockout mouse strain

Cytoplasmic injection of Cas9 mRNA (50ng/µL; LifeTech) and sgRNA#2 targeting exon 3 of FAM69C (Crispr_MmFam69c_Ex3_32_F: CACCGATCACAGAGGTGGAGCCGGT; Crispr_MmFam69c_Ex3_32_R: AAACACCGGCTCCACCTCTGTGATC) (20ng/µL) were provided to 191 fertilized C57BL/6 embryos, resulting in 54 pups born, to generate the FAM69C knockout mouse strain, using the University of California San Diego (UCSD) Transgenic Mouse Core Facility. FAM69C knockout mice were maintained on a C57BL/6J (Jackson Laboratory, RRID:IMSR_JAX:000664) mouse background.

### Immunohistochemistry

Fly heads were dissected as described previously (Shekhar et al., 2025). Briefly, after proboscis removal, heads were transferred to ice-cold 3% glyoxal solution (pH 4.0) for 1 hour, washed two nights in 25% (wt/vol) sucrose in phosphate buffer (pH 7.4), embedded in Optimal Cutting Temperature compound (EMS, Hatfield, PA), frozen in liquid nitrogen, and cryosectioned at 20 µm thickness on a cryostat (CM1950, Leica Microsystems). Sections were washed three times in PBST (PBS with 0.1% Triton X-100), blocked in 10% normal goat serum (NGS), and probed with primary antibodies diluted in 5% blocking solution. Images were acquired with a 20× NA-0.8 or 63× NA-1.4 oil-immersion objective on an inverted confocal microscope (LSM710 or LSM880 with Airyscan, Carl Zeiss; or Nikon AXR). All immunohistochemistry experiments were performed in three biological replicates using independent fly cohorts and identical acquisition settings. Experimenters were blinded to sample identity prior to image acquisition and quantification.

For mouse brain immunohistochemistry, mice were anesthetized by intraperitoneal injection of a lethal dosage of ketamine/xylazine (1 mL ketamine 100 mg/mL and 0.1 mL xylazine 20mg/mL in 8.9 mL 1x PBS), transcardially perfused with 1× PBS followed by 10% formalin, and brains were post-fixed in 10% formalin at 4°C overnight. Brains were embedded in 4% low-gelling-temperature agarose (Sigma-Aldrich), and 100 µm serial sections were collected into 1× PBS on a Leica VT1000S vibrating-blade microtome.For cryosections brains were placed in 30% sucrose at 4 degree Celsius for 24 hours, then embedded in OCT media (TissueTek), frozen and stored at -80 degree Celsius. Sections were washed, blocked in 10% NGS, probed with primary antibodies, and float-mounted on ProbeOn Plus slides (Fisher Scientific). Images were acquired on an LSM880 with Airyscan (Carl Zeiss).

### mRNA-FISH immunofluorescence

Fly heads were cryosectioned as described above. Sections were washed sequentially in 100% cold methanol (10 min), 70% cold ethanol (10 min), and 1 M Tris (pH 8.0, 5 min). Hybridization buffer [50% formamide, 2× SSC, 10% (w/v) dextran sulfate (Mw > 500,000), 1 mg/ml yeast tRNA] supplemented with 5′-Cy3-labeled oligo-dT(30) at 1 ng/µl was applied, and hybridization was carried out at 37°C for 1 hour in a humidified chamber. Sections were washed once in 4× SSC and once in 2× SSC (10 min each at 37°C), incubated with primary antibodies for 2 hours at 37°C, washed three times in 2× SSCT (2× SSC, 0.1% Triton X-100), and incubated with secondary antibodies (1:500) and Hoechst (1:4000) for 1 hour at room temperature. Images were acquired on an LSM880 with Airyscan (Carl Zeiss) using a 63× NA-1.4 oil-immersion objective.

### Hexanediol treatment

To assess the liquid-like properties of CSPR granules, 3–5 day-old brains of *aln²* adult flies were exposed to 5% 1,6-hexanediol for 30 minutes prior to fixation followed by staining protocol mentioned above. Granule dissolution was assessed by quantifying ATF4 and p62-positive punctae relative to controls.

### Quantification of fluorescence staining

Fluorescence images were quantified using ImageJ (NIH). For each antibody, a threshold was determined by removing the lowest signal in control samples to reduce background variation, and the same threshold was applied to all images within a staining batch. Brain-wide ATF4, XRP1, and p62 punctae were quantified after thresholding, and the number of punctae per brain was recorded. For cytosolic ATF4, XRP1, and p62 quantification in mouse brains, nuclei were first excluded by applying a nuclear mask in ImageJ, and the remaining cytosolic punctae were quantified. Cumulative distribution function (CDF) analysis of granule Feret’s diameter was performed in GraphPad Prism 10.3.1.

### Colocalization analysis

Colocalization within individual granules was assessed in two complementary ways using ImageJ (NIH). For the main figures, intensity profile line scans were drawn across individual punctae, and the normalized fluorescence intensities of each marker were plotted to evaluate the spatial overlap of their peaks. For the quantitative colocalization analysis (**Extended Fig. 3**), pairwise colocalization between XRP1, ATF4, and p62 was quantified using the Coloc2 plugin in ImageJ with Costes automatic thresholding, applied within regions of interest encompassing granule-containing areas. Pearson’s correlation coefficient and Manders’ coefficients (M1 and M2) were calculated per brain, and the statistical significance of colocalization was confirmed by Costes randomization (n = 4 brains).

### RNAseq

Total RNA was extracted from approximately 100 µl of pooled fly heads (male and female) using TRIzol (Invitrogen) following the manufacturer’s protocol. cDNA library preparation using the TruSeq Stranded mRNA Library Prep Kit (Illumina). Libraries were normalized, pooled, and sequenced on an Illumina NextSeq 2000 (P2 flow cell). FastQC (v0.11.2) was used for read quality assessment. At least 31 million unique reads per sample were mapped to the Drosophila reference genome using STAR (v2.5.3a). Read counts were generated with featureCounts, and differential expression analysis was performed with edgeR. Gene Ontology over-representation analysis was conducted with WebGestalt (https://www.webgestalt.org) using the Drosophila genome as reference, with an FDR < 0.05 cutoff. Data are available under BioProject PRJNA1068665.

### Statistics and reproducibility

No statistical method was used to predetermine sample size. Data were excluded only when identified as outliers by ROUT analysis (Q = 1%) in GraphPad Prism 10.3.1. Experiments were not randomized, and micrographs were blinded prior to quantification. Normality was assessed using the Anderson-Darling or Shapiro-Wilk test. Data were compared using an independent t-test (two groups) or one-way ANOVA followed by Tukey’s test for multiple comparisons (three or more groups). Bar graphs display medians with interquartile ranges. P values < 0.05 were considered statistically significant and are indicated in the corresponding figures.

